# Introgression of a 250kb haploblock from Eastern Fox Squirrels (*Sciurus niger*) to Grey Squirrels (*S. carolinensis*) underlies the repeated evolution of melanic morphs

**DOI:** 10.64898/2026.11.28.769819

**Authors:** Emma Hinchcliffe, Ian A. Warren, Nancy D. Moncrief, Helen McRobie, Nicholas I. Mundy, Henry L. North

**Affiliations:** Department of Zoology, University of Cambridge, Downing Street, Cambridge CB2 3EJ, UK; Girton College, University of Cambridge, Huntingdon Road, Cambridge CB3 0JG UK; Virginia Museum of Natural History, Martinsville, VA, 24112, USA; School of Life Sciences, Anglia Ruskin University, Cambridge CB1 1PT, UK

**Keywords:** Introgression, structural variation, MC1R, hybridization, melanism, *Sciurus carolinensis*, *Sciurus niger*, haploblock, convergent evolution, chromosomal inversion

## Abstract

The recurrence of melanic morphs across the vertebrate radiation provides a powerful system for understanding the repeatability, and therefore predictability, of evolution. Lineage-specific mutations of the *melanocortin-1 receptor* gene (*MC1R*) often underlie melanism, suggesting that parallel evolution at the genetic level explains the pattern of phenotypic convergence. A notable exception is observed in Eastern Grey Squirrels (*Sciurus carolinensis*) and Eastern Fox Squirrels (*S. niger*). Although the species diverged on the order of 6Mya, an identical *MC1R* haplotype, including a 24bp deletion (*MC1RΔ24*), segregates with melanic coat colour in both. Here we use whole-genome resequencing data from both morphs of the two species to test whether this is attributable to interspecific introgression. Although the two species are highly divergent genome-wide, patterns of genetic differentiation and genealogical discordance reveal that the *MC1RΔ24* allele was introduced to *S. carolinensis* through introgression from *S. niger*. The allele forms part of a large (∼250kb) sub-telomeric haploblock, which shows highly elevated linkage disequilibrium in *S. carolinensis* heterozygotes but freely recombines in the *S. niger* genomic background. Using patterns of synteny with an outgroup species, we propose that *MC1RΔ24* arose on a fixed (or high-frequency) chromosomal inversion derived in *S. niger*. The inversion was subsequently introgressed into *S. carolinensis*, resulting in the co-inheritance of *MC1RΔ24* and non-synonymous *S. niger*-derived alleles at other loci. Our results reveal how recombination and introgression interact to alter the genetic architecture of fitness-associated traits, and provide a new example of melanism arising through reticulated, non-parallel evolution.

## Introduction

There is longstanding interest in the question of whether repeated trait evolution in distinct taxa (phenotypic convergence) is often the result of independent mutations at the same genetic locus. If repeatedly-selected traits can only result from a small set of possible genetic changes, adaptive evolution will be highly mutation-limited and predictable at the molecular level (Losos 2011). Even with a high degree of mutational constraint, however, adaptation can potentially proceed rapidly if alleles are shared between lineages via common ancestry or hybridization (Barrett and Schluter 2008; Schumer and Rieseberg 2026). Though there are many valid definitions of parallel evolution, here we will use Stern’s framework in which convergent genetic evolution can either be categorised as parallel genetic evolution (*de novo* mutation in independent lineages) or collateral genetic evolution — i.e., alleles identical by descent in different populations either due to incomplete lineage sorting or introgression (Stern 2013).

Melanic coat colour polymorphisms, which occur within a remarkably wide variety of mammal species, provide a powerful system in which to investigate parallel genetic evolution (Hoekstra 2006; Eizirik and Trindade 2021). Due to its central position in the melanogenesis pathway, *melanocortin-1 receptor* (*MC1R*) is a major effect locus that has been repeatedly implicated in convergent melanism (Manceau et al. 2010; Martin and Orgogozo 2013). In Eastern Grey Squirrels (*Sciurus carolinensis*), McRobie et al. (2009) showed that a 24bp deletion in *MC1R* (hereafter *MC1RΔ24*), which ablates 8 amino acids, results in a melanic coat colour morph. This gain-of-function mutation increases the receptor’s basal activity (McRobie et al. 2014), likely through the loss of an acidic residue in the protein’s second transmembrane domain, which has been shown to mimic the effect of the ligand αMSH in similar mutations studied in different species (García-Borrón et al. 2005; McRobie et al. 2009). Eastern Fox Squirrels (*S. niger*), which diverged from *S. carolinensis* approximately 6.2Mya (Abreu-Jr et al. 2020), are also polymorphic for the same melanic coat colour. McRobie et al. showed that melanic morphs of *S. niger* in the northern and western regions of the species’ range also carry the 24bp deletion in *MC1R* and, remarkably, share an identical haplotype to melanic *S. carolinensis* individuals that includes abutting non-coding variants (McRobie et al. 2019). In both species, the mutational effect is one of incomplete dominance: all *MC1RΔ24* carriers have a melanic morph, but homozygotes (*MC1RΔ24+/+*) have a ‘jet black’ coat colour (McRobie et al. 2019). Although other explanations could not be completely ruled out in a single-locus analysis, McRobie et al. (2019) hypothesized that interspecific hybridization and introgression explains the identical haplotypes in the two species. The fact that mating attempts have been recorded between these sympatric species makes hybridization a compelling explanation, even though the level of divergence between the two species (∼6.2MYA) is substantial (Koprowski 1991; Abreu-Jr et al. 2020).

Here we aimed to (1) explicitly distinguish between parallel evolution, hybridization, and incomplete lineage sorting as explanations for the convergent genetic evolution of *MC1RΔ24* in these species, and (2) investigate genome-wide patterns of allele sharing and introgression between *S. carolinensis* and *S. niger*. To do so, we generated moderate-coverage (∼11X) whole-genome resequencing data of both *S. niger* morphs from museum specimens, and both *S. carolinensis* morphs. We use *S. carolinensis* samples collected in their invasive range in the UK, where they are established following a series of repeated introductions from the late 19^th^ century until the early 20^th^ century (Bertolino 2008).

## Methods

### Sample collection, phenotyping, DNA extraction, and sequencing

*S. carolinensis* samples were collected as roadkill in Cambridge, UK, in accordance with guidance from Natural England. All samples were confirmed to be deceased before collection, and laboratory work was carried out in accordance with relevant biological safety precautions. Whole-body tissue was transported to ultra-low temperature freezers at either Anglia Ruskin University or the Department of Zoology, University of Cambridge, prior to tissue dissection. Each sample was photographed to record coat phenotype and scored as ‘melanic’, ‘jet black’, and ‘non-melanic’ (as defined in McRobie et al. 2019) (Table S1). Hereafter, we use the term ‘melanic’ to refer to all melanic coat colour traits (including ‘jet black’) and ‘wild type’ (WT) to refer to non-melanic coat colours.

Tissue was dissected from tongue and leg muscle and stored in EtOH at -80°C. *S. niger* muscle tissue was isolated from museum specimens (Virginia Museum of Natural History and Denver Museum of Nature and Science), as previously reported in McRobie et al. (2019). Extractions were carried out using Kučka and Chan’s high molecular weight magnetic bead DNA extraction protocol (2022). DNA concentration was measured using a fluorometer. Sequencing libraries were prepared using a tagmentation-based approach with custom-made tn5 transposase (Picelli et al. 2014). DNA concentration and insert size were assessed using a Qubit™ fluorometer and TapeStation (Agilent Technologies) respectively before pooling. Equal amounts of each library were pooled together, then sequenced (150bp paired-end) using an Illumina NovaSeq 6000 (Novogene UK). Sample metadata is provided in Table S1.

### Mapping and filtering

In addition to newly generated sequencing data, we used previously published fastq files generated from Eurasian Red Squirrel (*S. vulgaris*) samples collected in Scotland (Marr et al. 2025) (shared via personal communication) for analyses that required an outgroup (see below). For all samples, raw fastq files were trimmed using fastp v1.0.1 (Chen et al. 2018) and aligned to the *S. carolinensis* reference assembly mSciCar1.2 (Mead et al. 2020b) using BWA v0.7.19 (Li and Durbin 2009). Duplicate reads were identified and removed using Picard MarkDuplicates v3.4.0 (Broad Institute 2023). GATK v3.8-1-0 (McKenna et al. 2010) was then used to realign insertion-deletion variants.

For newly sequenced samples, an additional filtering step was then carried out to remove reads which may derive from Squirrelpox virus (SQPV) — a double-stranded DNA virus with genes encoding MHC class I-like molecules, which could be sufficiently similar to the host genome to result in mis-mapping and erroneous signatures of allele sharing between individuals. The same pipeline was used to align reads to the SQPV genome (accession HE601899) (Darby et al. 2014). Although mapping rates were marginally above zero for the SQPV genome for all samples, reads mapping to this genome were removed from host-mapped .bam files prior to variant calling.

The mean depth of coverage — calculated as the average across all scaffolds using mosdepth 0.3.14 (Pedersen and Quinlan 2018) — for samples sequenced here for the first time (*S. carolinensis* and *S. niger*) was 11.05X (range: 7.59-16.55). The mean depth of coverage for the outgroup *S. vulgaris* samples was 4.61X (range: 3.77-5.23). Mean depths per individual are reported in Table S1.

### Variant calling

We produced two callsets: one variant call format (VCF) file comprising *S. carolinensis* samples (7 melanic, 8 wildtype) and *S. niger* samples (4 wildtype, 4 melanic) (‘call set 1’, *N*=23), and the other also including 14 *S. vulgaris* samples for analyses that required an outgroup (‘call set 2’, *N*=37).

For call set 1, we called variants using bcftools mpileup v1.23 (Danecek et al. 2011; Li 2011) and the same software was used to apply base filters (AC=AN, MQ < 30). The combined VCF was filtered using VCFtools v0.1.15 (Danecek et al. 2011) to retain biallelic SNPs with a minimum quality score of 30, minor allele frequency (MAF) ≥ 0.05, and no more than 10% missing data per site. We retained sites with mean sequencing depth between 5X and 15X, and individual genotype calls with at least 5 supporting reads. For call set 2, we used the same pipeline as call set 1 but with more permissive filter thresholds to reflect the higher variation in depth of coverage when including *S. vulgaris* samples: a missing data threshold of 75%, minimum depth of 3X per site and genotype, and a maximum depth of 20X per site and genotype.

To associate *MC1RΔ24* genotypes with phenotypes, we also used an insertion-deletion (indel) variant-calling pipeline for *S. carolinensis* and *S. niger* samples. To identify the *MC1R*Δ24 variant, we first identified the *MC1R* locus from the *Sciurus carolinensis* reference genome annotation (mSciCar1.2) on Chromosome 16 (NC_062228.1; positions 189,916-193,097). Using the filtered .bam files, we used GATK v4.6.2.0 (McKenna et al. 2010) HaplotypeCaller per sample and CombineGVCFs across samples. Joint genotyping for chromosome 16 was carried out using GenotypeGVCFs, and indels were retained using SelectVariants. As expected, a 24bp deletion in *MC1R* at position 192815 was identified and could be genotyped for all samples (Table S1).

### Likelihood-based principal components analysis (PCA)

We used likelihood-based PCA to visualise genome-wide and locus-specific clustering patterns. Genotype likelihoods were estimated from the filtered .bam files using ANGSD v0.941 (Korneliussen et al. 2014). Sex chromosomes were excluded from downstream analyses. The ANGSD flag -GL 1 was used to estimate genotype likelihoods, and the major and minor allele was inferred using -doMajorMinor 1. A minimum mapping quality and minimum base quality of 20 was implemented (-minMapQ 20, -minQ 20), and only reads that mapped uniquely were retained (-uniqueOnly 1). The per-Base Alignment Quality correction (-baq 1) was also used, and the mapQ parameter was adjusted for excessive mismatches (-C 50). Failed, duplicated, and secondary reads were also removed (-remove_bads 1).

Principal components analysis was implemented using genome-wide sites and locus-specific variants surrounding the *MC1R* region using PCAngsd v1.36.4 (Meisner and Albrechtsen 2018). Local PCA along Chromosome 16 was analysed using WinPCA v1.2.1 (Blumer et al. 2025). PCA was performed in non-overlapping windows of 100kb, using genotype likelihoods. To examine the *MC1R* locus in greater detail, WinPCA was also run across the first 400kb of Chromosome 16, using 3kb non-overlapping windows.

### Patterns of genetic differentiation and allele-sharing, and tests for introgression

To quantify patterns of genetic differentiation between species and phenotypes, we calculated *F*_*ST*_ in 20kb non-overlapping windows across chromosome 16 using python scripts described in Martin et al. (2014).

We used topology weighting to visualise genealogical discordance along chromosome 16. Using call set 1, topology weighting was performed using TWISST v0.2 (Martin and Van Belleghem 2017). Filtered VCFs were converted to .geno format and PhyML (Guindon et al. 2010) was used to reconstruct local trees for Chromosome 16 in 50 SNP sliding windows. The general time-reversible substitution model (Lanave et al. 1984) was used with optimised tree topology, branch length, and rate parameters. Results were visualised in Python using Matplotlib, where topology counts were converted to proportional weightings and plotted as a stacked area against genomic position.

To map patterns of allele sharing at the site level, we inferred local ancestry using the genome polarisation method DIEM via the R package diemr v1.5.5 (Baird et al. 2023). Briefly, this method uses an expectation maximisation procedure to iteratively update the ‘polarity’ of biallelic sites (at which genotypes can be assigned ancestry 1, ancestry 2, or heterozygous) given the genome-wide hybrid indices of the individuals analysed, updating the hybrid index with each iteration until convergence is achieved. To quantify patterns of allele-sharing consistent with introgression, we calculated the *f*_*d*_ statistic in 10kb and 50kb windows (with a minimum of 200 usable sites for both) for a range of test topologies using python scripts described in Martin et al. (Martin et al. 2014). We also implemented a two-taxon test for introgression, estimating Mackintosh and Setter’s *A*_*m*_ statistic using estimate_Am.py (Mackintosh and Setter 2024) at block sizes of 2^*k*^ bp for *k*=2-16 using sites on all autosomal scaffolds of at least 10Mb.

### Linkage disequilibrium (LD), synteny analysis, and non-synonymous variant annotation

To investigate putative structural variants, we quantified LD patterns among samples and synteny patterns between reference assemblies. Pairwise LD was calculated separately for the full set of *S. carolinensis* samples and those heterozygous for *MC1RΔ24*, and for all *S. niger* samples, using PLINK v1.9.0 (Purcell et al. 2007). Pairwise *r*^2^ values were computed for the first 2Mb of Chromosome 16. LD heatmaps were generated using Matplotlib. The *Sciurus vulgaris* reference assembly (mSciVul1.2) was used for synteny analysis (Mead et al. 2020a). The reference genomes for *S. carolinensis* and *S. vulgaris* were aligned using Minimap2 (Li 2018). Alignments shorter than 5,000bp or with a mapping quality ≤20 were excluded from further analysis. Pairwise synteny and sequence identity between assemblies were visualised in Python. The available reference assembly for *S. niger* (Kang et al. 2021) was too fragmented to interpret patterns of synteny.

To identify non-synonymous variants, SNPs in the first 250kb of Chromosome 16 were annotated using BCFtools csq (Danecek and McCarthy 2017) with the mSciCar1.2 reference assembly and its associated GFF annotation.

## Results

### MC1RΔ24 is inherited in a ∼250kb haploblock of S. niger alleles in S. carolinensis

As previously reported by McRobie et al. (2009, 2019), all individuals of both species carrying at least one *MC1RΔ24* allele had a melanic phenotype, and all those with two copies had a jet black coat colour (Table S1). Genome-wide, *S. carolinensis* and *S. niger* samples clustered by species in principal component space (fig. 1A). In contrast, for loci surrounding the *MC1R* locus (+/- 20kb windows), *S. carolinensis* samples clustered by *MC1RΔ24* genotype (i.e., by phenotype), with the jet black individual (*MC1RΔ24* +/+) clustering with all *S. niger* individuals (fig. 1B). To visualise the pattern of clustering continuously across loci, we used windowed PCA. Across chromosome 16, individuals clustered by species, consistent with the genome-wide PCA (fig. S1). The only region of chromosome 16 in which PC1 did not separate individuals by species was a ∼250kb subtelomeric region including *MC1R* (fig. 1C). For *S. carolinensis* samples in this region, *MC1RΔ24* -/- individuals retained a constant level of divergence consistent with the chromosome-wide background, while the jet black *MC1RΔ24* +/+ individual clustered completely with *S. niger* samples. Heterozygotes were intermediate (fig. 1C).

**Figure 1:**
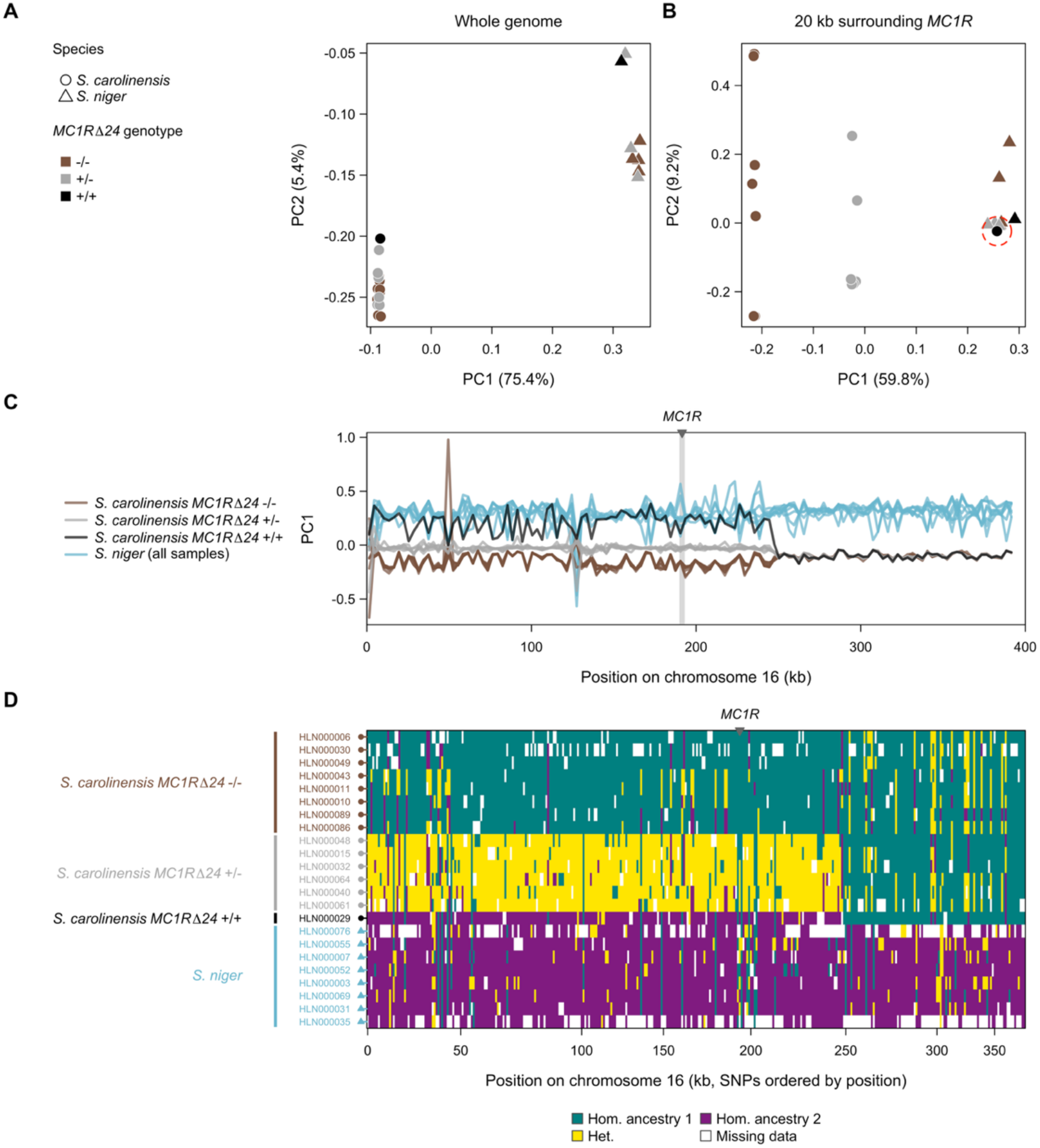
*MC1RΔ24* sits on a ∼250kb haploblock. **(A)** PCA using genome-wide genotype likelihoods. Individuals labelled by *MC1RΔ24* genotype and species. **(B)** PCA using genotype likelihoods within 20kb either side of *MC1R* on chromosome 16. The jet-black *MC1RΔ24*+/+ *S. carolinensis* sample clusters with all *S. niger* samples (red dashed circle). **(C)** Windowed PCA using genotype likelihoods at sites in the terminal 400kb of chromosome 16. Each line is one individual. **(D)** Genome polarization implemented in DIEM for genotype calls on the terminal 400kb of chromosome 16. SNPs ordered by position, so chromosomal position depends on the density of segregating sites. Colours correspond to the ‘polarity’ (dominant ancestry 1 or dominant ancestry 2) for each position. Here ancestry 2 corresponds to *S. niger* ancestry.

To confirm that this pattern was consistent across methods and genotyping approaches, we assigned local ancestry by applying the genome polarisation method, DIEM (Baird et al. 2023) to a genotype call-set. This method confirmed the span of the putatively *S. niger*-derived ancestry block (fig. 1D). This method also confirmed that the species’ ancestry remained highly distinct across the rest of the chromosome (fig. S2). Based on the DIEM genotype polarities, which offered finer resolution than windowed PCA, we estimated that the ancestry block extended to a locus between positions 241460 and 248912 on chromosome 16 (scaffold NC_062228.1) on the mSciCar1.2 assembly (Mead et al. 2020b). Again consistent with these results, topology weighting showed that most sites on chromosome 16 conformed to the species tree (fig. S3), with the exception of the ∼250kb region of interest (fig. S4).

To further investigate local patterns of genetic differentiation between species and morphs, we calculated *F*_*ST*_ in 20kb windows for the terminal 2Mb of chromosome 16. Consistent with the results above, *F*_*ST*_ was low when comparing melanic and non-melanic *S. niger*, and when comparing melanic and non-melanic *S. carolinensis*, with the notable exception of the first ∼250kb of chromosome 16 for the latter comparison (fig. S5). Melanic *S. carolinensis* and melanic *S. niger* samples were highly differentiated except the 250kb region, and the same pattern was observed when comparing melanic *S. carolinensis* and non-melanic *S. niger* (fig. S5). By contrast, non-melanic *S. carolinensis* samples showed a consistent pattern of high divergence when compared to both phenotypic categories of *S. niger* (fig. S5). This result is consistent with the hypothesis of McRobie *et al*. (McRobie et al. 2019) — that the haploblock containing *MC1RΔ24* arose in *S. niger* and was introgressed into *S. carolinensis*. However, these results do not explicitly rule out the possibility of incomplete lineage sorting (ILS).

### Introgression between *S. carolinensis* and *S. niger*

To further investigate patterns of allele-sharing, we used two methods that quantify patterns of asymmetry in gene trees relative to expectations under ILS. First, we calculated *f*_*d*_ (Martin et al. 2014) using the test topology (((*carolinensis* _WT_, *carolinensis* _melanic_), *niger*), *vulgaris*) such that positive values of *f*_*d*_ indicate excess allele sharing between melanic *S. carolinensis* and *S. niger* compared to wild-type *S. carolinensis*. As expected, we observed positive values of *f*_*d*_ in the haploblock region of interest identified above (fig. 2A), but not elsewhere in the genome (fig. S6). This confirms that the pattern of allele sharing is not expected under ILS. However, this is not a comprehensive test for introgression — the sample sets were defined with respect to the phenotype of interest, and therefore any introgression unrelated to this particular trait goes unmeasured. To explicitly test for introgression, we estimated Mackintosh and Setter’s *A*_*m*_ statistic (Mackintosh and Setter 2024). When calculated using autosome-wide genotypes for all samples, *A*_*m*_ was significantly below zero for small spans, and changed sign above a span of 256bp (fig. 2B). This pattern is expected only in cases of post-divergence gene flow from lineage A to lineage B (in this case *S. carolinensis* to *S. niger*). The same pattern was observed regardless of whether melanic or non-melanic *S. carolinensis* samples were included. As expected, for chromosome 16 genotypes specifically, *A*_*m*_ showed a reverse trend (gene flow from *S. niger* to *S. carolinensis*), though due to the small proportion of usable sites *A*_*m*_ was not significantly different from zero (fig. S7). Interestingly, a similar pattern was observed for both melanic and non-melanic *S. carolinensis*, suggesting either that the results for both phenotypic classes in fig. S7 reflect a lack of statistical power, or that other loci on chromosome 16 show signs of gene flow from *S. carolinensis* to *S. niger*.

**Figure 2:**
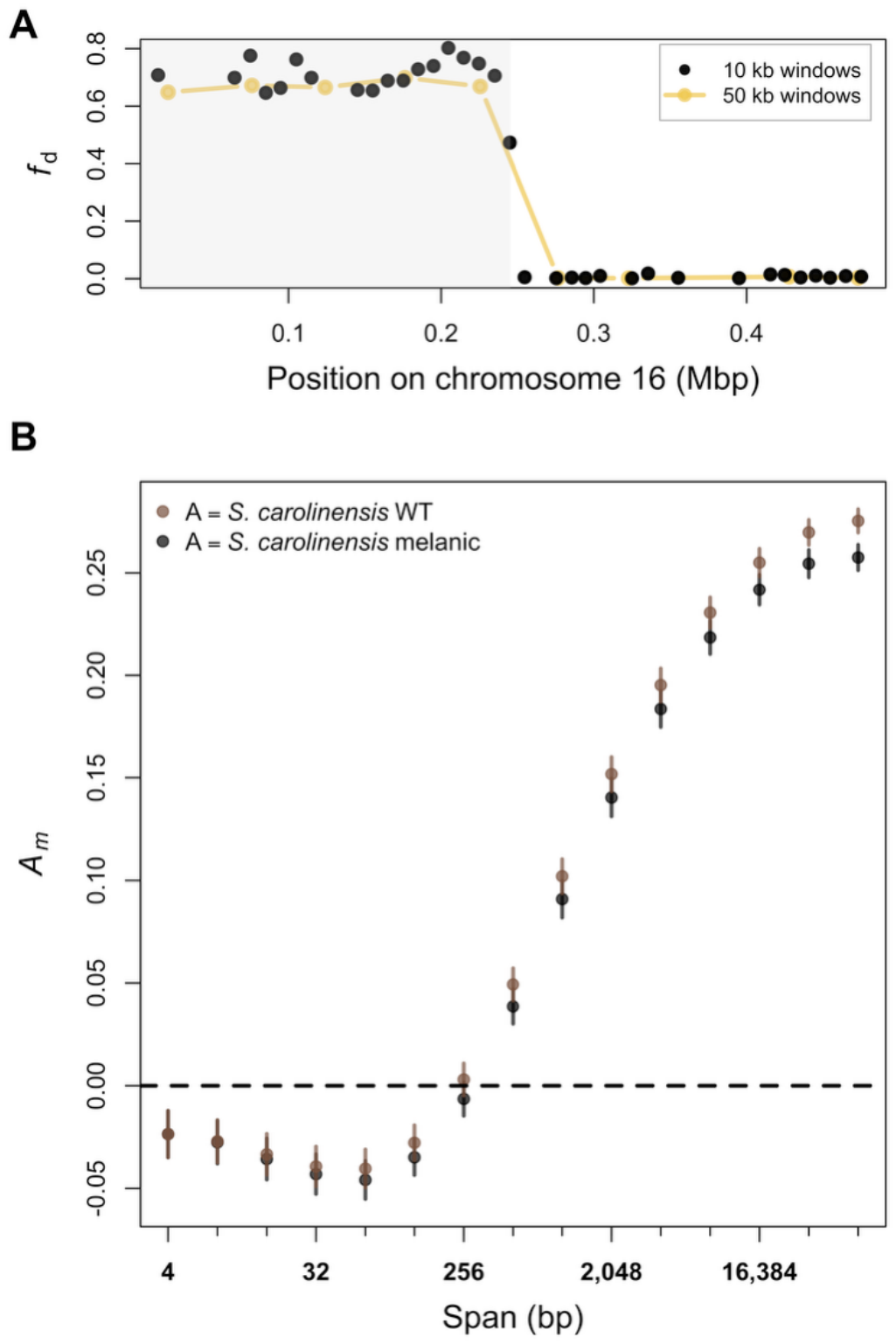
Allele-sharing between *S. carolinensis* and *S. niger*. **(A)** *f*_*d*_ calculated in 10kb and 50kb windows using the test topology (((*carolinensis* _WT_, *carolinensis* _melanic_), *niger*), *vulgaris*) such that positive values of *f*_*d*_ indicate excess allele sharing between melanic *S. carolinensis* and *S. niger*. Shaded region shows the ancestry block size inferred from fig. 1D. **(B)** *A*_*m*_ calculated for a range of spans across all autosomes. Brown points show results where lineage A is non-melanic S. carolinensis samples, and black for results where A consists of all melanic S. carolinensis samples. In both cases lineage B consisted of all *S. niger* samples. Negative values of *A*_*m*_ at small spans indicate gene flow from lineage A to B.

Altogether, the *f*_*d*_ and *A*_*m*_ statistics both provide evidence of introgression following speciation. As hypothesised, the haploblock on which *MC1RΔ24* arose was introduced to *S. carolinensis* from *S. niger*, though it appears that most autosomal gene flow occurs in the other direction — from *S. carolinensis* to *S. niger*. We next sought to understand the block structure of *S. niger*-derived ancestry surrounding *MC1R*.

### Patterns of LD and synteny point to a *S. niger*-derived chromosomal inversion

We hypothesised that a chromosomal inversion could explain the lack of recombination between *S. niger* and *S. carolinensis* alleles surrounding *MC1R*. Specifically, the results presented above could be explained by a chromosomal inversion fixed in one of the two species prior to introgression. If true, we would expect elevated linkage disequilibrium in *S. carolinensis* heterozygotes but not in WT *S. carolinensis*. To test this, we calculated *r*^2^ between pairs of sites in the first 2Mb of chromosome 16. As predicted, *r*^2^ was elevated in the 250kb region of interest when calculated among all *S. carolinensis* samples, but not when calculated using non-melanic *S. carolinensis* samples or the full set of *S. niger* samples (both putative homokaryotypes for alternative haplotypes) (fig. 3). Therefore, recombination is suppressed between alternate *MC1RΔ24* haplotypes in *S. carolinensis* but not within *S. niger*, consistent with introgression of an inversion polymorphism. The lack of elevated LD in the region of interest for *S. niger* samples is also consistent with the inversion mutation preceding the *MC1RΔ24* mutation. To investigate whether other potentially fitness-associated alleles co-segregate with the *MC1RΔ24* allele in the recombination-suppressed haploblock, we identified non-synonymous sites in the region of interest. Three nonsynonymous mutations in *AFG3-like 1* co-segregated with the introgressed haploblock in *S. carolinensis* (fig. S8).

**Figure 3:**
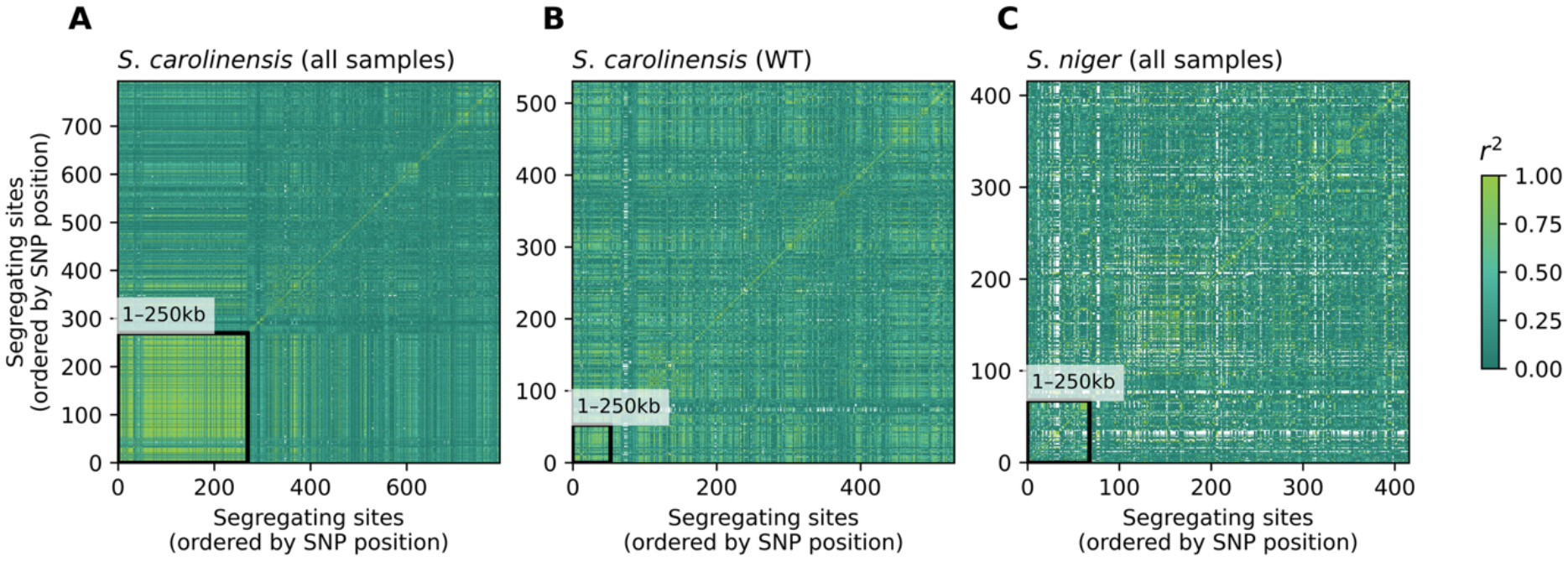
Locally elevated linkage disequilibrium between *MC1RΔ24* heterozygotes in *S. carolinensis* but not *S. niger*. **(A)** Pairwise linkage disequilibrium (*r*^2^) between pairs of sites in the first 2Mb of chromosome 16 for all *S. carolinensis* samples (*N*=15, 794 segregating sites of which 270 are in the first 250kb of the chromosome). White boxes indicate positions where *r*^2^ could not be calculated due to missing data. **(B)** As for (A), but among only non-melanic (wild type) *S. carolinensis* samples (*N*=8, 531 segregating sites of which 53 are in the first 250kb). **(C)** As for (A) but among all *S. niger* samples (*N*=8, 416 segregating sites of which 68 are in the first 250kb).

An inversion polymorphism also predicts reversed gene order between *S. carolinensis* and *S. niger* chromosomes in the region of interest, however the draft *S. niger* assembly (Kang et al. 2021) was too fragmented for syntenic comparison. We instead compared chromosome-scale assemblies of *S. carolinensis* and *S. vulgaris*, reasoning that *S. vulgaris* is an outgroup representing the ancestral orientation. *S. carolinensis* and *S. vulgaris* are colinear surrounding *MC1R* (fig. S9). This result provides no evidence for or against a chromosomal inversion. It does reveal, however, that if recombination suppression is due to a chromosomal inversion, the inversion must be derived in *S. niger*.

## Discussion

Our results demonstrate that collateral evolution by hybridization — not parallel evolution — explains the convergent evolution of *MC1RΔ24*, and the phenotypic convergence of melanic morphs in *S. niger* and *S. carolinensis*. This adds to a growing list of examples of hybridization driving convergent melanism: in wolves, snowshoe hares, and mountain hares (Anderson et al. 2009; Jones et al. 2018; Giska et al. 2019). The most parsimonious explanation for phenotypic polymorphism, especially when this polymorphism recurs across species, is balancing selection (Jamie and Meier 2020). Across mammal species, melanic morphs have been associated with thermoregulation and crypsis (Eizirik and Trindade 2021). Among the Sciuridae, darker pelage is associated with shadier, rainier, and warmer habitats (Leyva et al. 2026). In *S. niger* specifically, there is mixed evidence for the hypothesis that visual predators impose spatially varying selection for cryptic melanic morphs (Kiltie 1989, 1992). In *S. carolinensis*, there is evidence of urban-rural clines in melanic morph frequency, potentially due to spatially varying selection (Cosentino et al. 2023). We note that non-native populations of *S. carolinensis* in Great Britain have rapidly expanded following repeated introductions, and that the eco-evolutionary dynamics of range expansions can result in high trait frequencies even if those traits are fitness-neutral or mildly deleterious (Miller et al. 2020). Nonetheless, it is hard to explain the evolution of melanism in both species in the absence of some form of balancing selection. Therefore, introgression has introduced genetic variation to *S*. carolinensis that had already been shaped by the process of selection in *S. niger*, facilitating adaptive evolution more rapidly than the relatively slow process of *de novo* mutation.

In addition to demonstrating locus-specific introgression from *S. niger* to *S. carolinensis*, we were surprised to find that most gene flow genome-wide occurred from *S. carolinensis* to *S. niger* (fig. 2B). With the data available we could not identify which loci showed evidence of gene flow in this direction, though this is an obvious next question. Future work using additional outgroups or multispecies coalescent methods with higher-depth resequencing data could pinpoint the loci introduced to *S. niger* from *S. carolinensis*, and potentially whether this is driven by adaptive introgression. These data could also be used to more precisely estimate the timing of introgression relative to the timing of speciation. Additional whole-genome resequencing of *S. niger* samples would also present the opportunity to test for selective sweeps or patterns of variation consistent with balancing selection at *MC1R* or other sites that are co-inherited in *S. niger*.

Another surprising result was the large, recombination-suppressed haploblock on which *MC1RΔ24* sits. We have argued that this is a structural variant (24bp deletion) nested within a larger structural variant (a ∼250kb inversion). If this is the case, it highlights the important role of structural variation in adaptation, which has largely been overlooked due to the difficulty of calling structural variant genotypes with short-read data (Stuart et al. 2026). It is for this reason that we could not present definitive evidence for or against a chromosomal inversion (i.e. inverted synteny). The patterns we see cannot be explained by low baseline rates of recombination in the sub-telomeric region, as LD levels are not unusual in non-admixed *S. carolinensis* or *S. niger* in this region (fig. 3). However, other forms of structural variation can suppress recombination in a similar way to inversions (Corl et al. 2026). Regardless of the mechanism, we have shown that recombination is locally suppressed between heterozygotes in *S. carolinensis* but not *S. niger*. This creates the conditions for the *S. niger* haploblock to act as a supergene within *S. carolinensis*, but only if the other alleles on the haplotype were co-adapted through their effect on more than one discrete phenotype (Thompson and Jiggins 2014). Even if alleles at other genes in the haploblock are not co-adapted, it remains the case that introgression has altered the genetic architecture of the melanic phenotype such that it is contingent on the genomic background.

## Acknowledgements

This project was funded by Girton College, University of Cambridge, through the New Initiatives Fund. We are grateful to the College for its support. We are also grateful to Mareike Posner, Heath Hutchings, Julia Andersson, Callum Thomas, Dheeraj Halali, Erika Pinheiro de Castro, and Ned Perry for their help with sample coordination. Chris Jiggins provided valuable feedback on early drafts of this manuscript.

## Author contributions

**EH**: Formal analysis, visualisation, writing – original draft, review & editing, data curation, investigation (bioinformatics).

**IAW**: Investigation (lab work), data curation, methodology, writing – review & editing.

**NDM**: Resources, writing – review & editing.

**HM**: Resources, writing – review & editing.

**NIM**: Conceptualisation, supervision (of EH), writing – review & editing.

**HLN**: Conceptualisation, supervision (of EH), project administration, funding acquisition, data curation, formal analysis, visualisation, writing – original draft, review & editing, investigation (bioinformatics, sample collection, tissue dissection).

