## Supplementary material for "Introgression of a 250kb haploblock from Eastern Fox Squirrels (*Sciurus niger*) to Grey Squirrels (*S. carolinensis*) underlies the repeated evolution of melanic morphs": fig. S

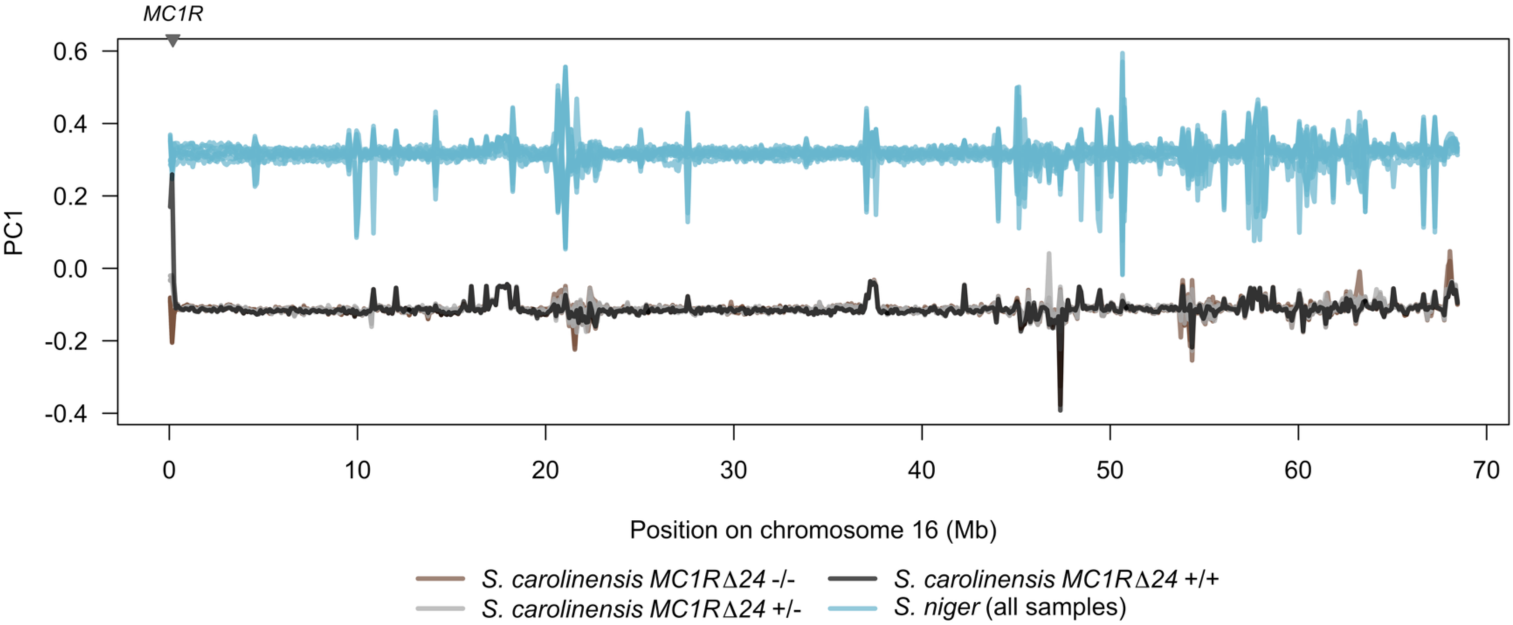


**Supplementary Figure S1**: Windowed PCA using genotype likelihoods for all samples. Each line represents one individual, with the vertical axis representing principal component 1 at a chromosome 16 locus. The position of *MC1R* is highlighted. *S. carolinensis* individuals are coloured by *MC1RΔ24* genotype, while all *S. niger* samples are coloured light blue.

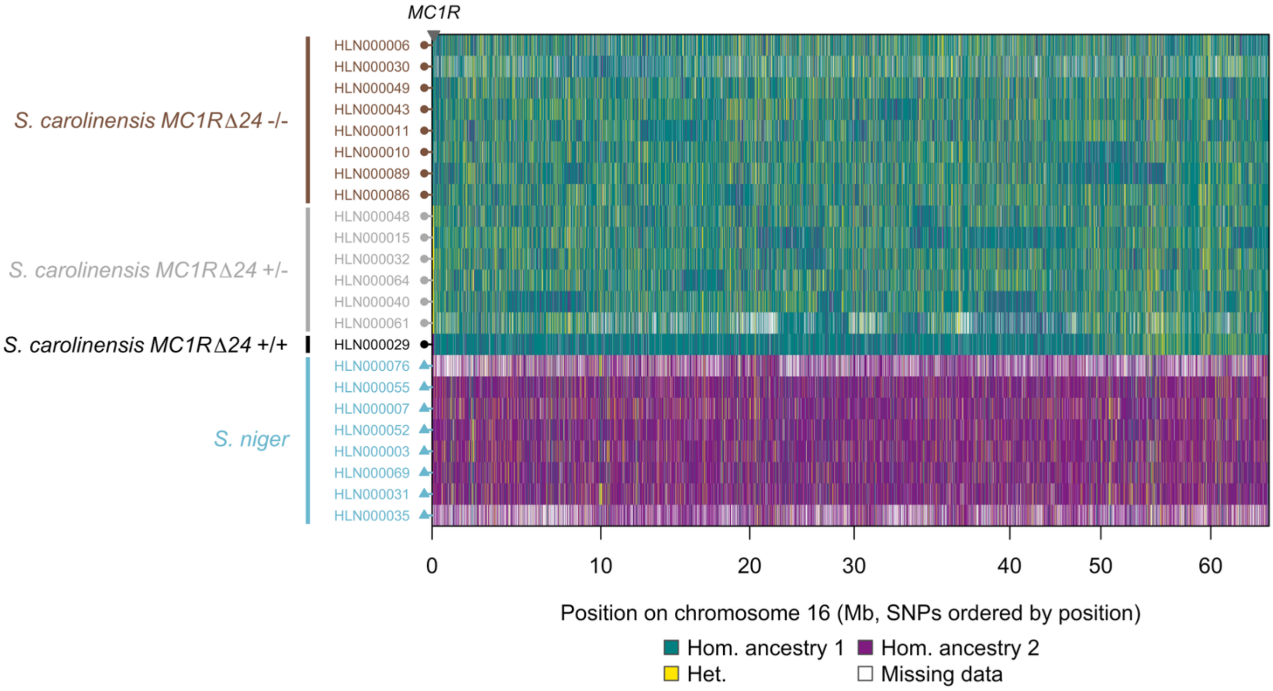



**Supplementary Figure S2**: Genome polarization implemented in DIEM for all genotypes on chromosome 16. Colours correspond to the ‘polarity’ (dominant ancestry 1 or dominant ancestry 2) for each position. Individual colours and shapes correspond to those in Figure 1 and supplementary figure S1.

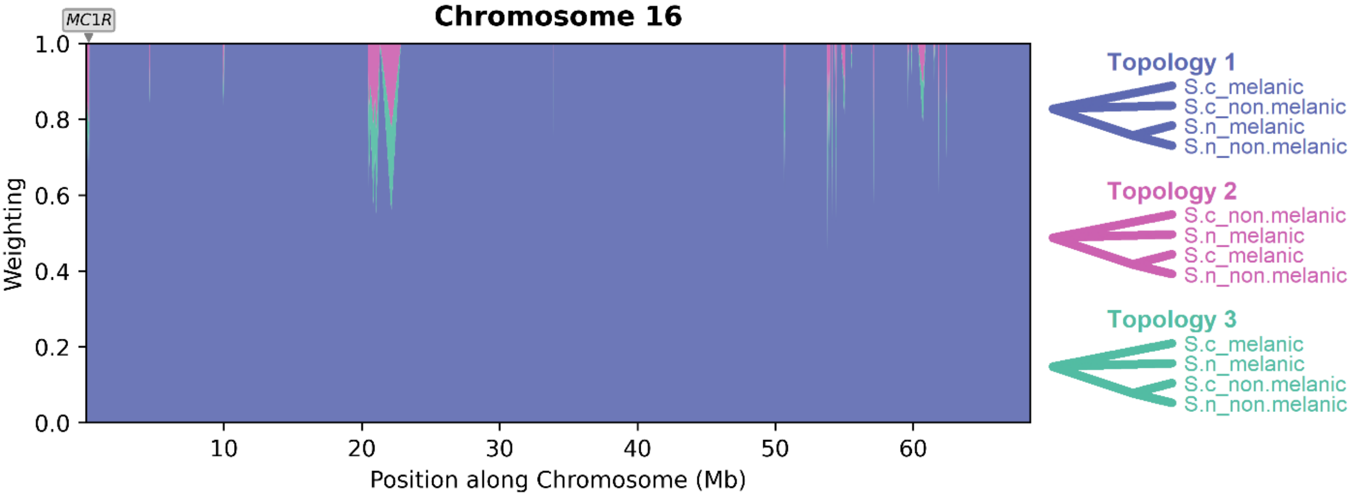



**Supplementary Figure S3**: Sliding window topology weighting on chromosome 16 using TWISST. The height of the colour at each locus indicates the topology weight (the proportion of subtrees supporting one of the corresponding topologies listed in the legend on the right). The position of *MC1R* is shown.

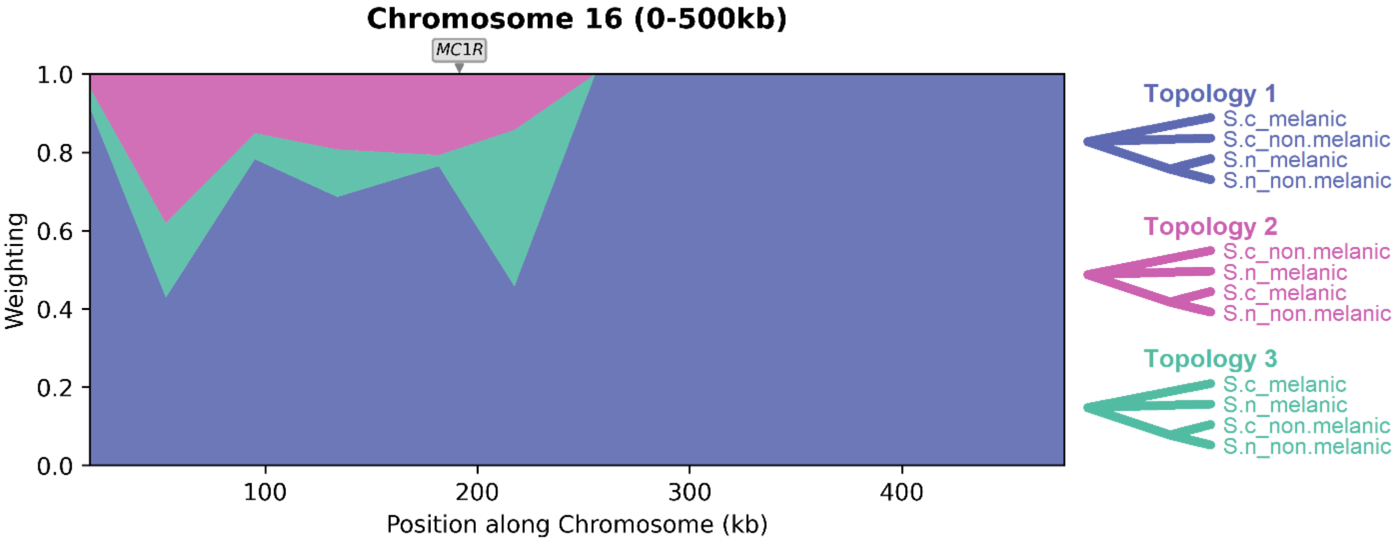


**Supplementary Figure S4**: Sliding window topology weighting for the first 500kb of chromosome 16. The height of the colour at each locus indicates the topology weight (the proportion of subtrees supporting one of the corresponding topologies listed in the legend on the right). The position of *MC1R* is shown.

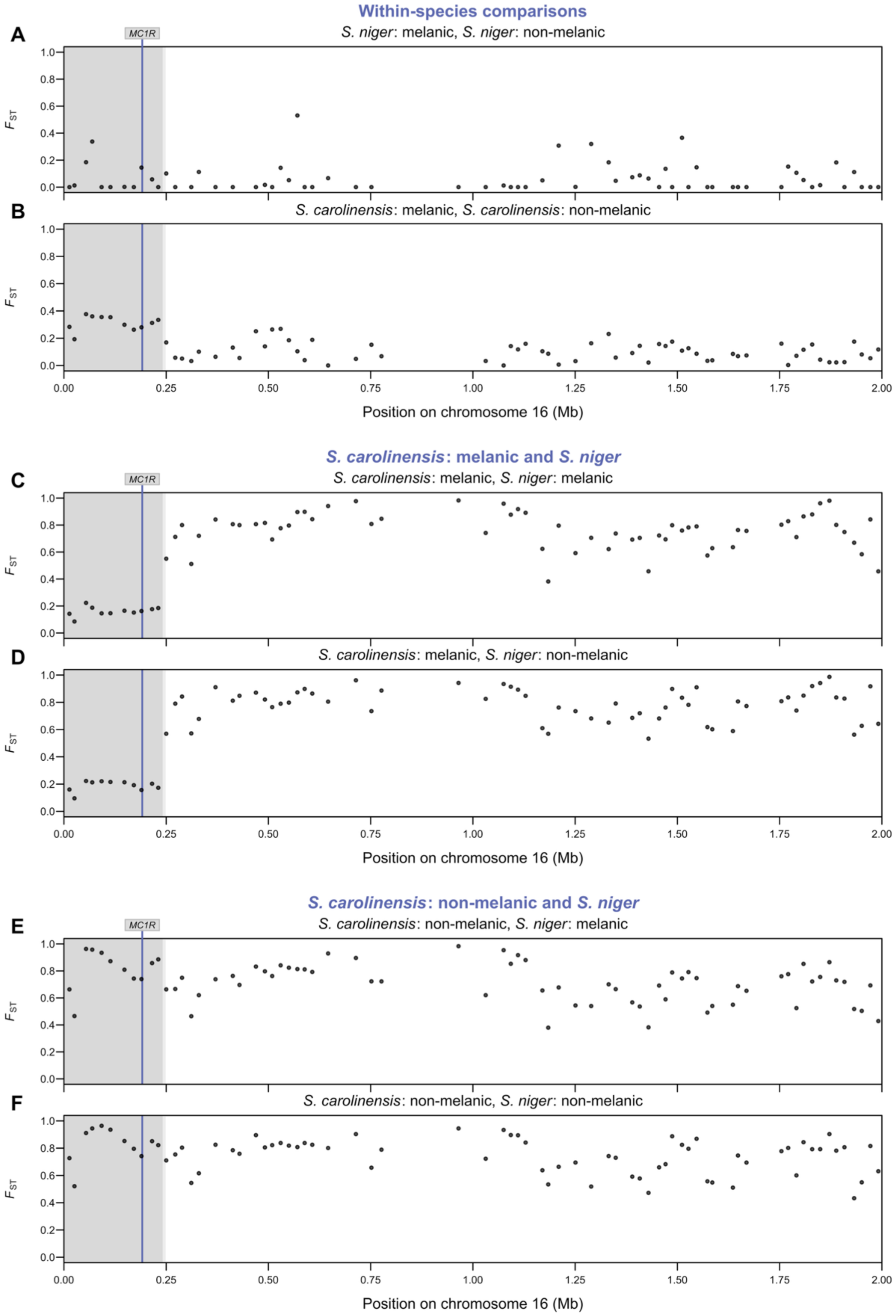


**Supplementary Figure S5**: Genetic differentiation ($F_{ST}$, 20kb windows with at least 10 usable sites per window) for within-species comparisons (**A,B**), melanic *S. carolinensis* versus both *S. niger* morphs (**C,D**) and all non-melanic *S. carolinensis* versus both *S. niger* morphs (**E,F**). Purple vertical line indicates the position of *MC1R*. Dark grey shaded region shows the *S. niger* ancestry block in fig. 1, with the light grey shaded region showing the region of uncertainty in the end of that ancestry block.

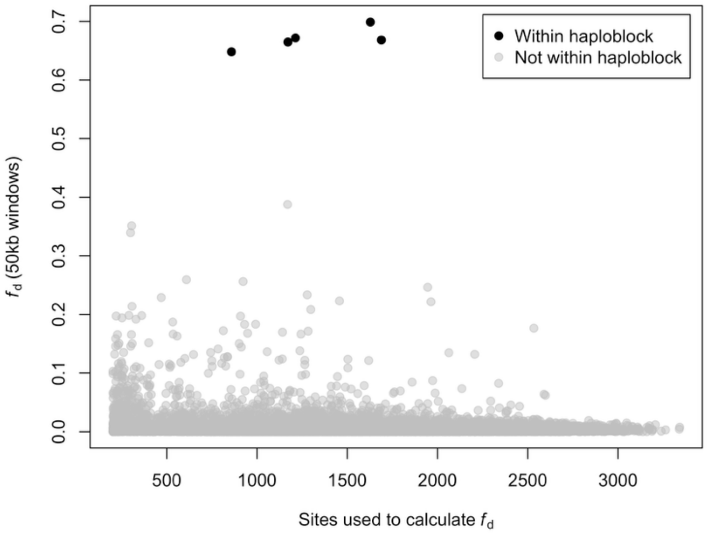


**Supplementary Figure S6**: $f_d$ calculated in 50kb autosomal windows with at least 200 usable sites using the test topology (((*carolinensis* $_{\text{WT}}$, *carolinensis* $_{\text{melanic}}$), *niger*), *vulgaris*) such that positive values of $f_d$ indicate excess allele sharing between melanic *S. carolinensis* and *S. niger*. The horizontal axis shows the number of sites used to calculate the statistic within each window. Black points are windows within the haploblock shown in Fig. 1D (between the first and $245186^{\text{th}}$ position on scaffold NC_062228.1 of the mSciCar1.2 assembly). All other points are not within this region.

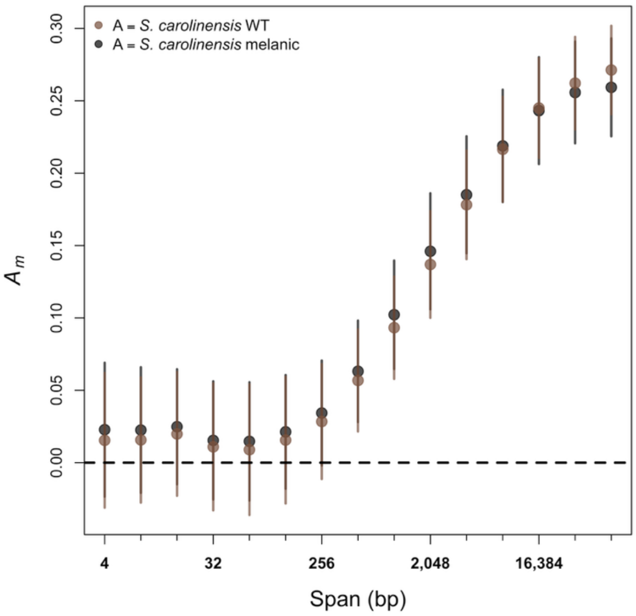


**Supplementary Figure S7**: $A_m$ calculated for a range of spans across chromosome 16. Brown points show results where lineage A is non-melanic *S. carolinensis* samples, and black for results where A consists of all melanic *S. carolinensis* samples. In both cases lineage B consisted of all *S. niger* samples. Significantly positive values of $A_m$ at small spans would indicate gene flow from lineage B to A.

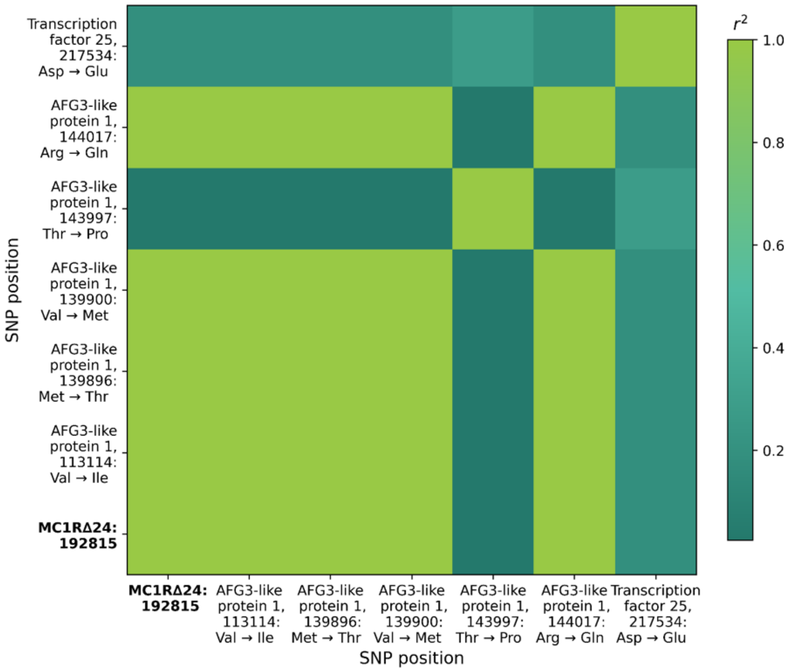


**Supplementary Figure S8**: Linkage disequilibrium ($r^2$) between *MC1RΔ24* and non-synonymous mutations within the terminal 250kb of chromosome 16 in *S. carolinensis*. The annotation name, position, and associated amino acid mutation is listed.

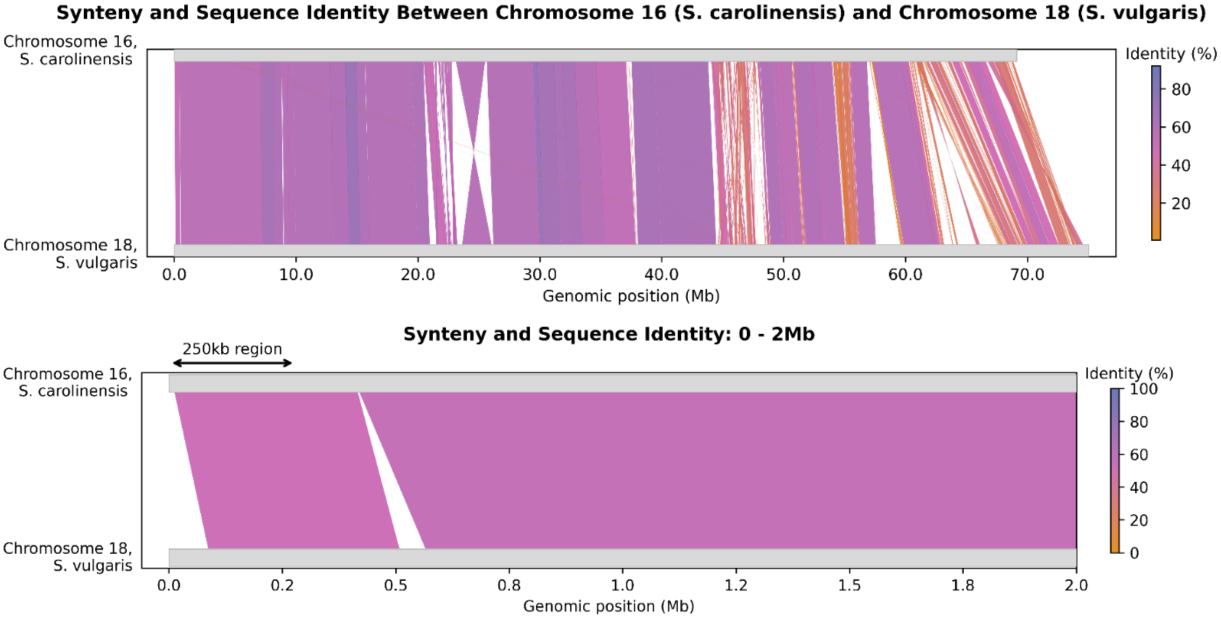


**Supplementary Figure S9**: Synteny and sequence identity between *Sciurus carolinensis* Chromosome 16 and the homologous chromosome in *Sciurus vulgaris* (chromosome 18). Upper panel: entire chromosome. Lower panel: the terminal 2Mb of chromosome 16.
